# The thermodynamic cost of a disease mutation is determined by the site, not by the substitution

**DOI:** 10.64898/2026.12.29.777343

**Authors:** Nikolay V. Dokholyan, Eugene V. Koonin

**Affiliations:** Departments of Neurology, Neuroscience, Pharmacology, Biomedical Engineering, Microbiology, Immunology, & Cancer Biology, University of Virginia, Charlottesville, VA, USA; Computational Biology Branch, Division of Intramural Research, National Library of Medicine, National Institutes of Health, Bethesda, MD, USA

**Keywords:** protein stability, folding free energy, missense variants, evolutionary constraint, population genomics

## Abstract

Missense mutations are the largest class of reported disease-causing variants, yet we cannot reliably predict which missense variants cause disease. These mutations often occur at evolutionarily conserved sites, many of which contribute to protein stability, suggesting that their destabilizing effect drives pathogenicity. Testing this connection requires comparing disease-associated mutations with a control cohort of mutations in the same proteins. Here, we show that the thermodynamic cost of a disease mutation depends primarily on the mutated position, not on the identity of the replacing amino acid. We computed the change in folding free energy, ΔΔG, for 14,537 curated disease-associated missense mutations across 373 human proteins and for a frequency-matched set of benign mutations in the same proteins. Destabilizing mutations outnumbered stabilizing ones 30:1 among disease-associated mutations, but only 8:1 among benign mutations, and 17.6% of disease-associated mutations destabilized the protein by more than 2 kcal mol⁻¹, compared with 3.7% of benign mutations. Most of the variance in ΔΔG is between positions, not among substitutions at a given position. Disease-associated mutations carry more chemically dissimilar replacements than expected from the genetic code and mutation biases, even at buried, invariant positions; missing lethal replacements therefore do not explain the observed effects. Evolutionary conservation stems from selection for both stability and function, whereas ΔΔG only reflects stability changes. Therefore, ΔΔG adds the most to conservation where evolutionary information is scarce, namely, at invariant sites and in protein families with little sequence divergence. Thus, ΔΔG calculations complement evolutionary information in interpreting missense mutations.

## Introduction

Missense mutations are the largest class of reported disease-causing variants (Stenson et al. 2017), but the impact of most missense variants found by genetic testing remains uncertain (Fayer et al. 2021). Interpreting these mutations remains the key challenge to genetic diagnosis (Richards et al. 2015). The impact of a mutation on the free energy of protein folding, ΔΔG, which reflects the effect on protein stability, offers one plausible explanation of mutational effects: a destabilizing mutation can impair protein function. It has been shown that changes in protein stability caused by mutations correlate with evolutionary conservation at the mutated positions (Dokholyan and Shakhnovich 2001). Because folded proteins are only marginally stable, typically, by a few kilocalories per mole, this correlation implies that protein destabilization could drive pathogenicity (Taverna and Goldstein 2002; Dokholyan 2008). A substitution that increases the free energy of a protein (positive ΔΔG ) depletes the folded population, and then, the resulting misfolding, aggregation, or accelerated degradation can cause disease. Structural surveys attribute a large share of disease-causing substitutions to loss of stability (Wang and Moult 2001; Yue et al. 2005). Large-scale predictions relate disease variants to perturbed stability (Casadio et al. 2011; Gerasimavicius et al. 2020): about 44% of disease-related variants, compared with 20% of polymorphisms, are predicted to change stability by more than 1 kcal mol⁻¹ in either direction (Martelli et al. 2016). We have previously proposed that destabilization is a common factor in inherited disorders with otherwise unrelated presentations (Redler et al. 2016).

Many widely used variant-effect predictions rely on evolutionary conservation (Ng and Henikoff 2003; Adzhubei et al. 2010) (Frazer et al. 2021; Cheng et al. 2023). Physics adds another layer to explain why selection favors some substitutions over others: proteins evolve under a marginal-stability constraint that determines which substitutions are accepted (DePristo et al. 2005; Serohijos and Shakhnovich 2014). A mutation can affect protein stability, biasing the population of functional states, but it can also affect the active site or other functionally important sites without changing protein stability. In addition, some residues, collectively denoted the folding nucleus, are responsible for proper protein folding (Abkevich et al. 1994; Fersht 1997; Gutin et al. 1998; Clementi et al. 2000; Dokholyan et al. 2000), so that their replacement, while not necessarily affecting protein stability, impairs the ability to reach the native, functional state.

When protein sequences are selected *in silico* solely for native-state stability, without regard to function or kinetics, the resulting conservation patterns resemble those of real protein families, with correlation coefficients between 0.50 and 0.71 across five structures (Dokholyan and Shakhnovich 2001). Selection for fold stability also suffices to evolve compact, globular folds from random sequences *in silico* (Sahakyan et al. 2025). Stability-driven selection thus seems to set a baseline of conservation at each position, and conservation beyond that baseline can be expected to mark residues important for function or folding kinetics (Dokholyan and Shakhnovich 2001). Because the folding-kinetics nucleus consists of only a few residues, their impact on the overall sequence conservation can be minor. The difference between the sets of evolutionarily conserved residues and those required for thermodynamic stability is likely to stem from residues that are functionally important but contribute little to stability.

To fully establish the connection between protein stability and disease, it is necessary to compare the thermodynamic cost of mutations with a control cohort of mutations at all sites, evolutionarily conserved or not. The mean stability effect of a set of disease-associated mutations is meaningless without comparison to the background of random missense changes in the same proteins, and that background is not zero because most substitutions mildly destabilize proteins (Tokuriki et al. 2007; Tokuriki and Tawfik 2009; Faure and Koonin 2015).

Here, we compute folding free-energy changes for 14,537 curated disease-associated missense mutations across 373 human proteins and compare these changes to those in a frequency-matched set of benign mutations in the same proteins. We find that destabilization dominates disease and that the mutated position rather than the identity of the replacing amino acid determines the cost.

## Results

### A structure-verified set of mutations associated with disease and a matched set of benign mutations

We assembled the disease-associated mutation set from curated UniProtKB entries with structured disease annotations: 14,537 mutations across 373 proteins. For each mutation, we computed the folding free-energy change using a Protein Data Bank (Berman et al. 2000) structure when available, and an AlphaFold model (Jumper et al. 2021; Varadi et al. 2024) otherwise. We obtained ΔΔG values for 12,725 mutations (Table 1). Of the remainder, 1,460 mutations fell in intrinsically disordered regions, and 352 had no structure covering the mutated residue. Although disordered regions often contribute to protein function, in part, because disordered elements become compact below the folding transition temperature (Ding et al. 2005), we could not computationally determine the contribution of pathogenic mutations in these regions. Of the 352 mutations without a covering structure, 349 were in 11 proteins exceeding 2,700 residues in length, such as fibrillin-1 and BRCA2 (above the length limit of full-length models in the AlphaFold database). Of the 12,725 mutations with ΔΔG values, we excluded 978 with low-confidence coordinates from all ΔΔG statistics, leaving 11,747 mutations with supported coordinates.

**Table 1:**
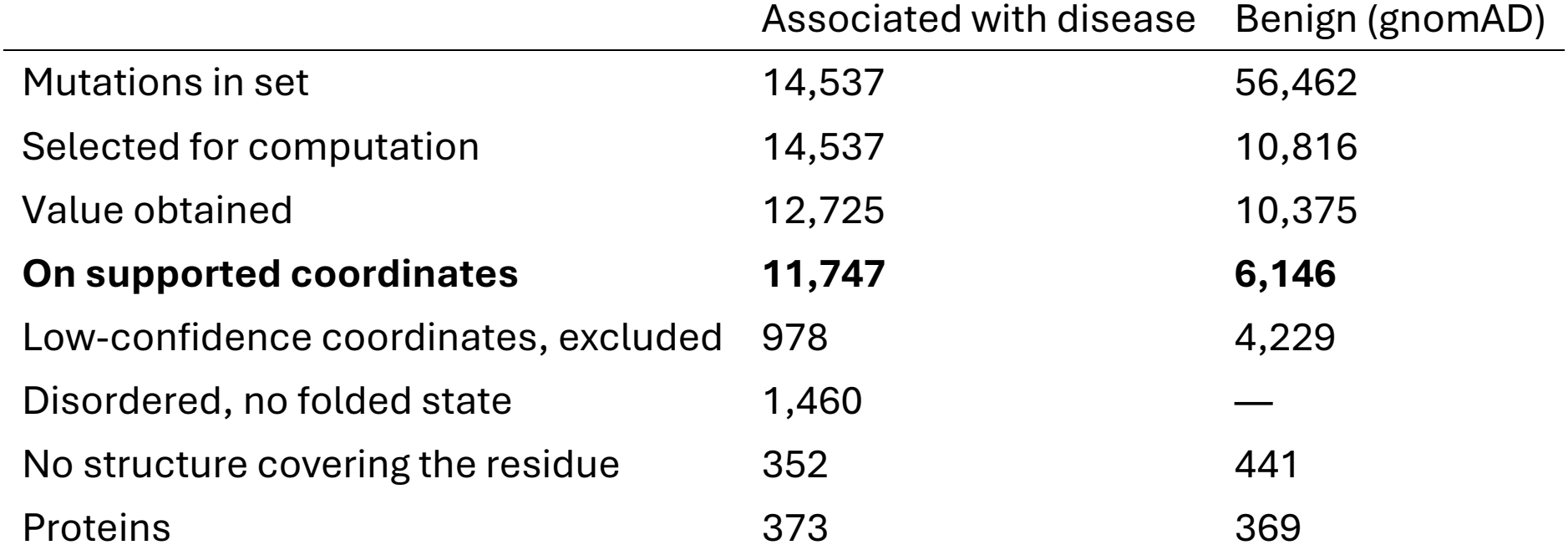
Cohort composition and structural coverage. Counts of benign mutations follow the wild-type residue check and the removal of alleles associated with disease.

|  | Associated with disease | Benign (gnomAD) |
|---|---|---|
| Mutations in set | 14,537 | 56,462 |
| Selected for computation | 14,537 | 10,816 |
| Value obtained | 12,725 | 10,375 |
| **On supported coordinates** | **11,747** | **6,146** |
| Low-confidence coordinates, excluded | 978 | 4,229 |
| Disordered, no folded state | 1,460 | — |
| No structure covering the residue | 352 | 441 |
| Proteins | 373 | 369 |

We drew benign mutations from gnomAD (Karczewski et al. 2020; Chen et al. 2024) for the same proteins. For each protein, we queried the transcript UniProt (UniProt Consortium 2025) designates as canonical. After removing variants represented among disease-associated mutations, 56,462 variants across 369 proteins remained. We matched these variants to disease-associated mutations, protein by protein, starting with the most common alleles, until the number of benign mutations in a protein equaled the number of disease-associated mutations or the eligible benign variants were exhausted (39 of 369 proteins). This procedure selected 10,816 benign mutations and yielded 6,146 values on supported coordinates. Low-confidence coordinates affected benign mutations far more than disease-associated mutations (41% versus 8% of the computed values) because benign mutations are more prevalent in poorly ordered regions. This contrast is noteworthy: counting disordered and low-confidence sites together, only 17% of disease-associated mutations (2,438 of 14,185) fall in poorly ordered regions, compared with 4,229 of 10,375 (41%) benign mutations. Thus, benign variation accumulates in poorly ordered protein regions. We omitted the low-confidence values from both sets to keep the comparison structurally consistent.

### Destabilization dominates disease

Protein destabilization is dominant among the effects of disease-associated mutations, with destabilizing amino acid replacements outnumbering stabilizing ones 30:1 (6,832 versus 224; Fig. 1a; Table 2). Benign mutations showed the same trend, but the asymmetry (8:1) was fourfold weaker (ratio of the two asymmetries 4.0; 95% bootstrap interval 3.0–5.3; Fisher’s exact test, P = 2 × 10^-^⁴⁴). The ΔΔG of disease-associated mutations averaged +0.99 kcal mol⁻¹, compared to +0.35 kcal mol⁻¹ for benign mutations (difference 0.64 kcal mol⁻¹; 95% bootstrap interval 0.57–0.71; Mann–Whitney P < 10⁻³⁰⁰; Fig. 1b,c). In 163 of the 192 proteins with at least five mutations in both sets, disease-associated mutations had the higher mean (mean per-protein difference across the 192 proteins 0.53 kcal mol⁻¹; Fig. 1d; sign test, P = 8 × 10⁻²⁴). The difference therefore holds within individual proteins.

**Fig. 1:**
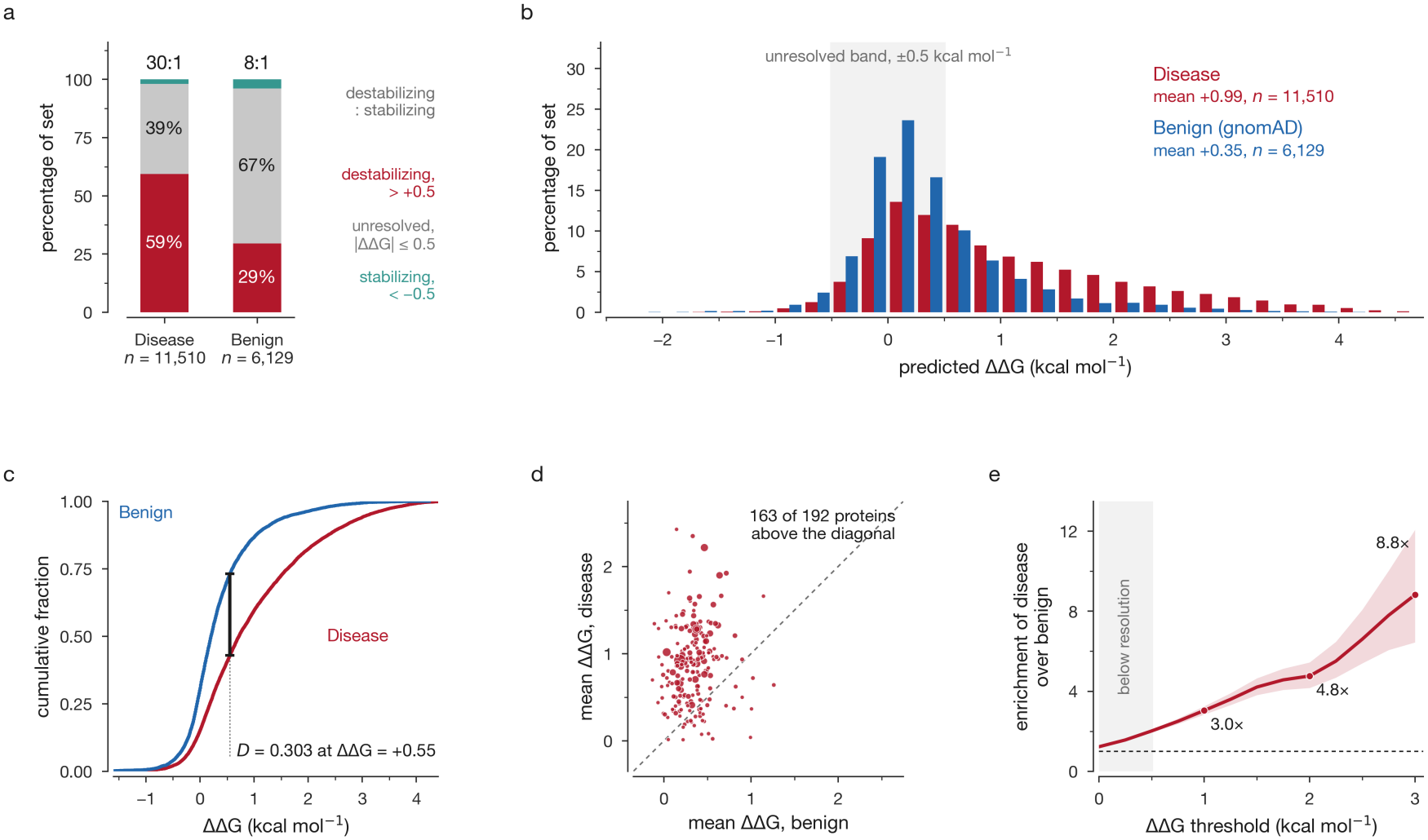
Mutations associated with disease are more destabilizing than benign mutations in the same proteins. **a**, Directional composition of each set, with the unresolved interval shown as unresolved rather than as neutral; the ratio above each bar is destabilizing to stabilizing. **b**, Distribution of computed folding free-energy change in each set, as a percentage of that set; the shaded band marks the interval within which values are not resolved. **c**, Cumulative distributions; the vertical bar marks the maximum separation between them. **d**, Mean effect per protein for mutations associated with disease against benign mutations, for the 192 proteins with at least five mutations in both sets; symbol area scales with the number of mutations. **e**, Enrichment of mutations associated with disease over benign mutations as a function of severity threshold, with 95% intervals; the shaded region lies below the resolution of the method.

**Table 2:** Directional composition of each set. Restricted to the proteins represented in both sets with values on supported coordinates.

|  | Associated with disease (*n* = 11,510) | Benign (*n* = 6,129) |
|---|---|---|
| Destabilizing, > +0.5 kcal mol<sup>−1</sup> | 6,832 (59%) | 1,807 (29%) |
| Unresolved, \|ΔΔG\| < 0.5 | 4,454 (39%) | 4,085 (67%) |
| Stabilizing, < −0.5 kcal mol<sup>−1</sup> | 224 (2%) | 237 (4%) |
| **Destabilizing : stabilizing** | **30 : 1** | **8 : 1** |
| Exceeding 2 kcal mol<sup>−1</sup> | 17.6% | 3.7% |

The asymmetry increased with the magnitude of the destabilizing effect: disease-associated mutations are three times as frequent as benign mutations above 1 kcal mol⁻¹, nearly five times as frequent above 2 kcal mol⁻¹, and almost nine times as frequent above 3 kcal mol⁻¹ (95% confidence intervals 2.8–3.3, 4.2–5.4, and 6.4–12.1, respectively; Fig. 1e). The primary difference lies in the frequency of mutations with a major effect rather than in the average: about one in six disease-associated mutations exerts an effect greater than 2 kcal mol⁻¹, compared with about one in 27 benign mutations.

More than one third of the disease-associated mutations fall within ±0.5 kcal mol⁻¹. This band matches the error of the method (0.47 kcal mol⁻¹; Methods). It also lies below the thermal energy at body temperature (RT ≈ 0.6 kcal mol⁻¹), so a change of this magnitude shifts the folding equilibrium only modestly. Better methods would therefore resolve the sign of these values but would not make them consequential. We expect most of these mutations to be close to neutral for stability, although a larger effect could not be ruled out for any one of them. We classify these mutations as unresolved.

### The cost of mutations is a property of the position

We found that the mutated position, not the identity of the replacing amino acid, determined the energetic cost. We compared positions in proteins that carried several distinct disease alleles, allowing us to separate the contribution of the site from that of the substitution. Across 471 positions with three or more distinct disease alleles, most of the variance in the destabilization effect was between positions rather than among the substitutions at a position (intraclass correlation 0.58; 95% bootstrap interval 0.53–0.63; F test, P < 10⁻¹⁷⁰; Fig. 2a,b). The pooled standard deviation of ΔΔG among alleles at the same position was 0.65 kcal mol⁻¹, compared with 1.01 kcal mol⁻¹ among all 1,930 mutations at these positions.

**Fig. 2:**
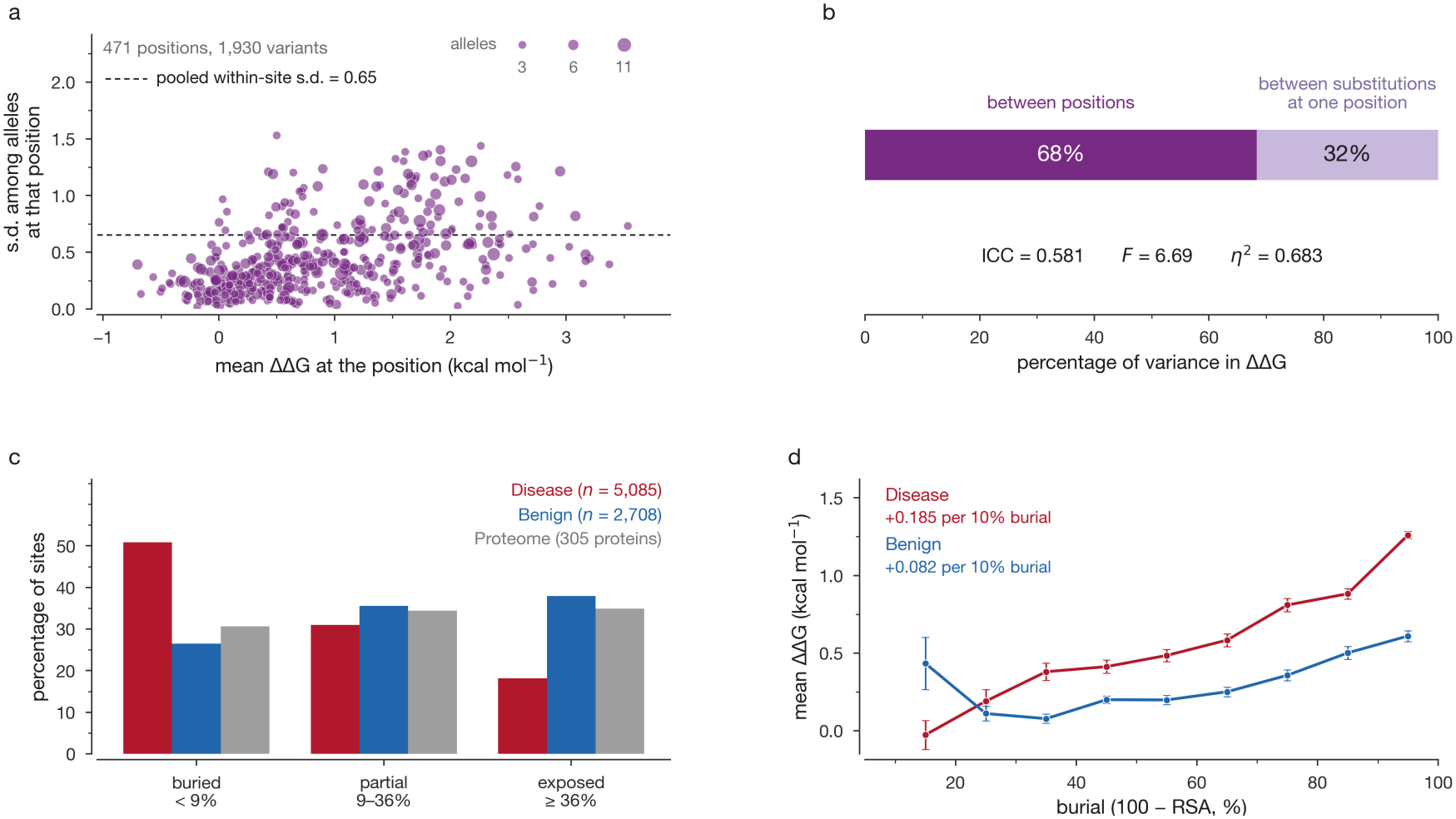
The free energy cost is a property of the position. **a**, Each symbol is one position that carries three or more distinct disease alleles: mean effect at that position against the spread among its alleles; symbol area scales with the number of alleles, and the dashed rule is the pooled within-site spread. **b**, Partition of the variance in computed effect between positions and among substitutions at the same position. **c**, Burial distribution of the sites of mutations associated with disease, the sites of benign mutations, and a proteome background computed independently from 305 AlphaFold models. **d**, Mean effect by burial decile in each set; error bars are standard errors of the mean.

The identity of the mutated position constrains the energetic consequence far more tightly than the identity of the replacement. This observation may not be surprising because the mutated residue contributes to protein stability not in isolation, but in the context of the other residues it interacts with. We interpret this finding as follows: the network of contacts that the native residue makes sets the cost of a substitution, and at a tightly packed position, most replacements disrupt this network. The same dependence of each residue on its structural neighbors underlies modern structure prediction methods such as AlphaFold and ESMFold (Jumper et al. 2021; Lin et al. 2023).

The dominant contribution of position to the effect of mutations seems to reflect, mostly, the burial of amino acid residues. Half of the disease-associated mutation sites are below 9% relative solvent accessibility, compared with about one quarter of the benign mutation sites (51% versus 26%; χ² test on the three burial classes, P < 10⁻¹¹⁵). The energy cost of a substitution rises with burial more than twice as steeply for disease-associated mutations as for benign mutations (slope ratio 2.3; 95% bootstrap interval 1.9–2.7; Fig. 2c,d). A buried position penalizes most of the occurring substitutions, whereas an exposed position tolerates most. This drastic difference likely reflects that buried sites have much larger interaction networks and therefore contribute more to protein folding.

The chemistry of the mutated residue also contributes, but to a smaller extent. Changes associated with residues that strongly affect backbone structure, such as gain or loss of proline, cysteine or glycine, as well as charge introduction, showed the largest mean free energy effects among the disease-associated mutations (proline, +1.64 kcal mol⁻¹; cysteine, +1.37; charge introduction, +1.34; glycine, +1.15; compared with +0.60 for exchanges among aliphatic and polar residues). The effects of cysteine gain or loss differed most between the two sets (+1.37 among disease-associated mutations versus +0.24 kcal mol⁻¹ among benign mutations; Mann–Whitney P = 5 × 10⁻⁵⁹). Other residues are more adaptable to changes through rotameric shifts while retaining the backbone’s dihedral angles.

The burial enrichment is a feature of disease-associated mutations rather than an artifact of our structural pipeline. A pipeline favoring buried residues would shift both sets equally. The benign mutations lie close to the burial distribution of the human proteome (26% versus 31% buried; Cramér’s V = 0.07), which we computed independently from 110,889 residues in 305 randomly sampled AlphaFold models. We used models rather than deposited structures because the latter cover proteins unevenly and often contain only isolated domains (Methods). By contrast, disease-associated mutations are markedly shifted toward buried positions (51% buried; V = 0.33; Fig. 2c).

### Disease-associated mutations carry excess radical replacements at all classes of sites

Excess of lethal mutations does not explain the small contribution of chemistry to the association of mutations with disease. A radical replacement resulting in embryonic lethality is invisible to us because it is not fixed in the population. If lethality removes radical replacements, disease-associated mutations should carry few of those, at least at buried, highly conserved positions. To test this prediction, we scored each substitution using the BLOSUM62 matrix (Henikoff and Henikoff 1992), which is based on the frequency of amino acid replacements compared to random expectation. A replacement is considered radical when its score is negative, that is, when evolution accepts it less often than it would by chance. We then compared the observed fraction of radical replacements with the fraction expected from mutation rates alone, given the wild-type residues of each set (see Methods). We found that disease-associated mutations include significantly more radical replacements than the mutational supply predicts: 60% versus 54% expected (observed/expected 1.12; 95% bootstrap interval 1.09–1.14; P = 2 × 10⁻⁶⁸; mean BLOSUM62 score −0.90). By contrast, benign mutations included significantly fewer radical replacements than the supply predicted, 42% versus 49% expected (observed/expected 0.86; 0.85–0.87; P < 10⁻³⁰⁰; mean score −0.28). Both departures from the expectation held across all burial classes and conservation levels (Fig. 3a).

**Fig. 3:**
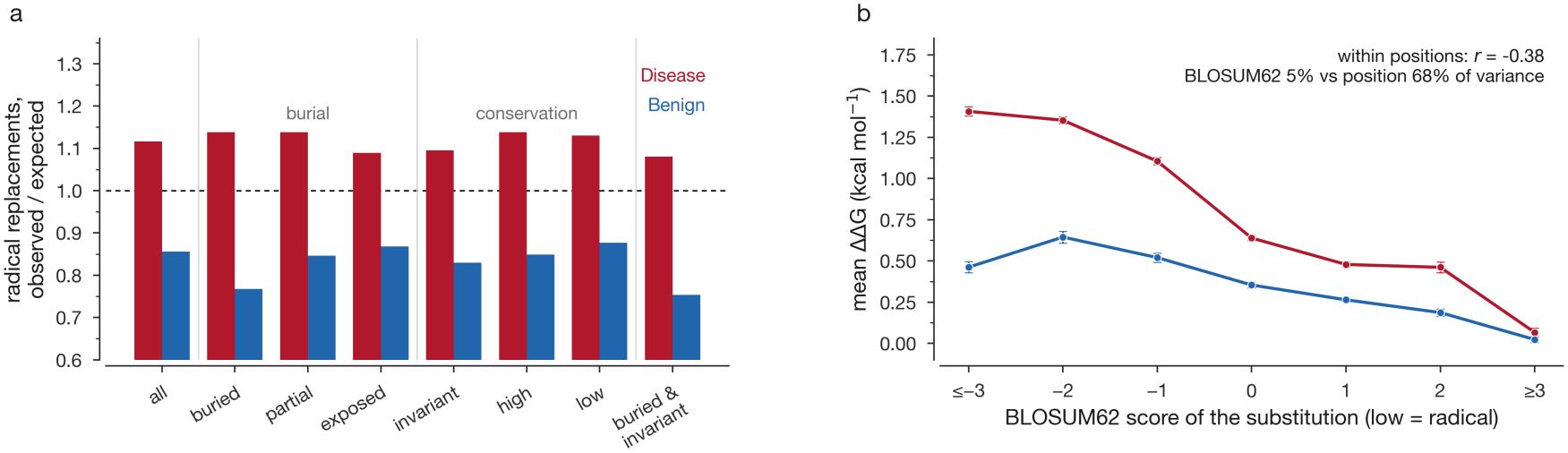
Substitution chemistry of disease-associated and benign mutations. **a**, Fraction of radical replacements (BLOSUM62 score below 0) observed in each set divided by the fraction expected from mutational dataset given each variant’s wild-type residue, for all variants and by burial and conservation class; the dashed rule marks no departure from dataset. **b**, Mean computed effect by BLOSUM62 score in each set, with standard errors; the inset text gives the within-position correlation and the shares of variance attributable to chemistry and to position at residues with three or more distinct disease alleles.

If lethal mutations were missing from the disease catalog, radical replacements would be most strongly depleted at buried, invariant positions. At these positions, disease-associated mutations were radical 1.08 times as often as expected (95% bootstrap interval 1.02–1.13; P = 5 × 10⁻⁵), so the excess persists where lethality would remove it. The excess of radical replacements at the invariant buried positions did not differ significantly from the excess among all other disease-associated mutations (1.12; difference −0.04; −0.10 to 0.02; bootstrap P = 0.16; Fig. 3a), but was smaller than the excess at buried positions that are not invariant (1.22; 1.17–1.27; difference −0.14; −0.20 to −0.08; bootstrap P < 0.001).

These observations are compatible with the expected loss of some lethal radical replacements from the catalog. Assuming that buried positions that are not invariant reflect the excess of radical replacements expected without lethality, missing lethal replacements have a modest effect, lowering the excess by about 0.14, without reversing the sign of the difference. Chemistry does affect the energy cost: the computed cost fell steadily as the BLOSUM62 score increased in both sets (Fig. 3b), and among alleles at the same position, more radical replacements were usually more destabilizing (within-position *r* = −0.38; 95% confidence interval −0.43 to −0.34). However, chemistry accounted for only about 5% of the total variance at multi-allelic positions, whereas position identity accounted for 68%. This small contribution of chemistry was not due to chemical similarity among the alleles at a given position: their BLOSUM62 scores varied almost as much within a position (pooled standard deviation 1.5 units) as across all mutations (1.6 units). Thus, the replacements at a position differed widely in chemistry, yet their ΔΔG values differed little.

### Evolutionary conservation and ΔΔG measure overlapping but distinct constraints

Evolutionary conservation and ΔΔG do not measure the same quantity: conservation reflects every selective constraint on a position, including stability, folding kinetics and function, whereas ΔΔG measures only the change in stability caused by a particular substitution. The two measures overlap through this shared component. Conservation discriminates between the disease-associated and benign sets slightly better than ΔΔG, whereas combining the two measures performs better than either one of them alone (Fig. 4a,b; area under the curve, AUC: 0.72 for conservation, 0.69 for ΔΔG, and 0.76 for the combination; the gain of the combination over conservation is 0.041, 95% bootstrap interval 0.031–0.052). Among the disease-associated mutations, however, the two measures are only weakly correlated (*r* = 0.13; 95% bootstrap interval 0.09–0.17; Fig. 4c). This weak correlation, along with the improvement from combining the two measures, seems to suggest that distinct factors were involved. However, as shown previously, selection for stability alone reproduces conservation profiles with correlation coefficients of 0.5 to 0.7 (Dokholyan and Shakhnovich 2001). Thus, the weak correlation appears to reflect differences in how the two measures vary, not their independence.

**Fig. 4:**
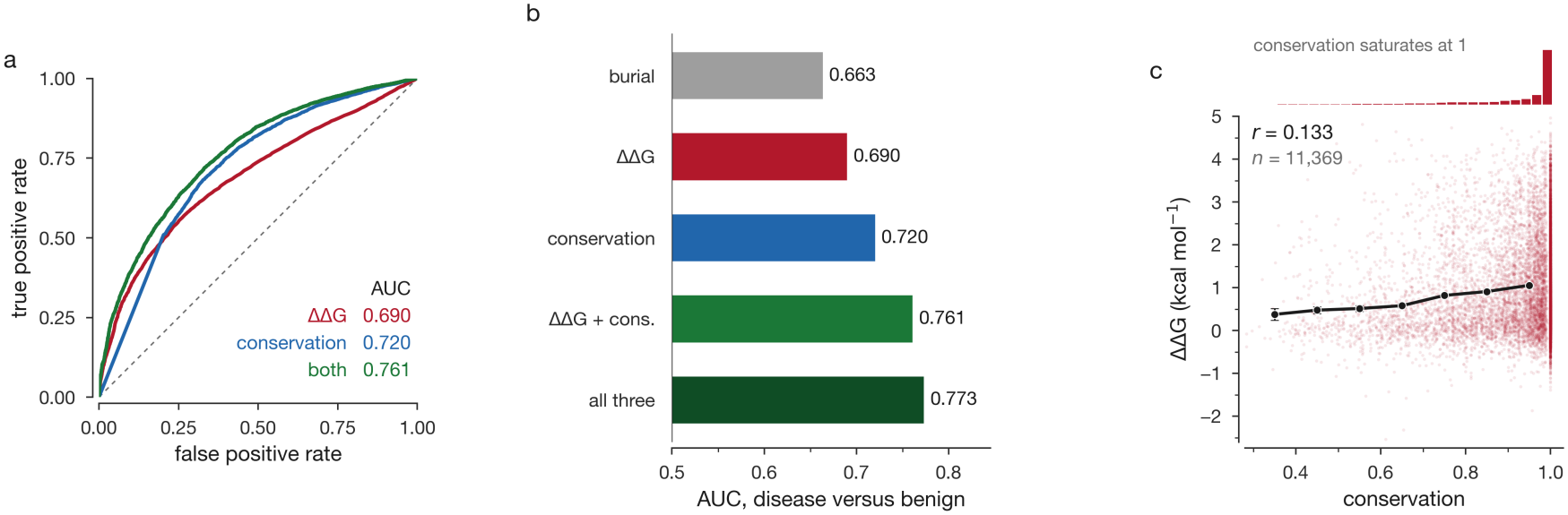
Conservation and ΔΔG measure overlapping but distinct constraints. **a**, Receiver operating characteristic curves for separating mutations associated with disease from benign mutations. **b**, Area under the curve for each discriminator. The bottom bar is decisive: at fully conserved positions, where the alignment discriminates no further, ΔΔG still separates the two sets. **c**, Conservation against ΔΔG among mutations associated with disease; black symbols are means by conservation decile with standard errors. The marginal histogram explains why the correlation is a poor guide to the relationship: conservation reaches the maximum of the scale at half of the positions of mutations associated with disease.

We consider three such differences. First, conservation describes a position as a whole, whereas ΔΔG describes the impact of a single substitution at that position. Averaging ΔΔG over the substitutions at a site, however, did not detectably increase the correlation with conservation (r = 0.18 versus 0.17 for single substitutions at the same 465 positions; 95% bootstrap interval of the difference −0.01 to 0.04), so this difference contributes little. Second, conservation integrates over evolutionary time and averages away the error inherent in any single calculation near the resolution limit. Third, and most important, conservation saturates. Half of the disease-associated mutations (51%) occur at positions at the top of the conservation scale (invariant positions), compared with 20% of benign mutations and 32% of all positions in these proteins (Fig. 4c, marginal histogram) because highly similar vertebrate orthologs dominate the sequence clusters of human disease genes. At invariant positions, conservation does not discriminate at all, whereas ΔΔG still separates disease-associated mutations from benign mutations (AUC 0.64; 95% bootstrap interval 0.62–0.67; Fig. 4b, bottom bar).

The decomposition also explains the small advantage of conservation in the discrimination between disease-associated and benign mutations. Conservation captures the stability baseline along with the additional signal from function and folding kinetics (Dokholyan and Shakhnovich 2001; Dokholyan 2005), whereas the folding energy calculation captures only the stability term. A measure based on two constraints is expected to outperform one based on a single constraint, and it does, even if modestly (AUC difference 0.031; 95% bootstrap interval 0.006–0.052). Combining the two measurements therefore mostly restores resolution where the evolutionary record becomes uninformative, rather than adding an independent axis.

Relative solvent accessibility adds almost nothing once we include ΔΔG (AUC 0.768 without and 0.773 with the accessibility values; Fig. 4b). The free energy calculation already accounts for burial, so accessibility adds little information beyond ΔΔG.

### ΔΔG is most informative for shallow alignments

Alignment depth determines the added value of ΔΔG. Explicit stability calculations are expected to be most useful when alignments provide the least resolution, and we tested this prediction in two ways (Fig. 5a,b). First, we ranked proteins by the fraction of invariant alignment positions, a direct measure of how little divergence each family spans, and divided them into terciles. Adding ΔΔG to conservation improved discrimination across all three terciles, with gains increasing as alignments became more saturated: 0.032 (95% bootstrap interval 0.025–0.039) for the deepest alignments, 0.044 (0.037–0.052) for the intermediate tercile, and 0.056 (0.044–0.067) for the shallowest tercile. In parallel, the correlation between ΔΔG and conservation among disease-associated mutations decreased from 0.21 to 0.14 to 0.09 as alignments became shallower. The two measurements converge when the alignment is highly informative, as expected if they share the stability component. Second, we stratified mutations by site conservation. Within each stratum, conservation carried little information (AUC 0.53–0.58), whereas ΔΔG retained most of its discriminating power (AUC 0.61–0.68, including 0.64 at invariant sites).

**Fig. 5:**
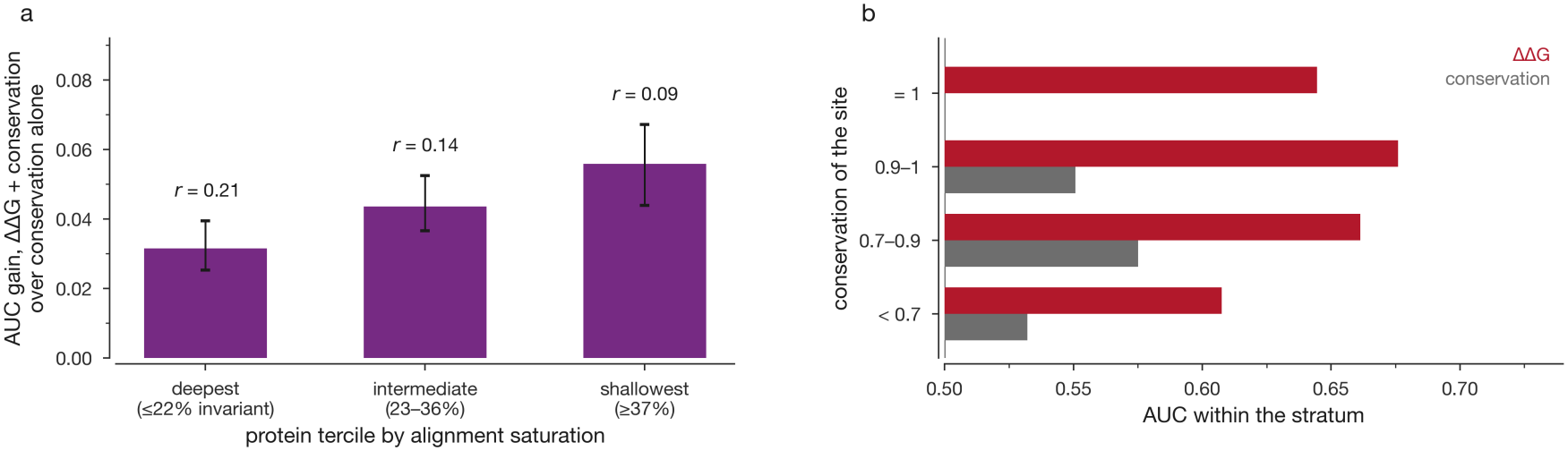
Where ΔΔG adds to conservation. **a**, Gain in area under the curve from adding ΔΔG to conservation, by protein tercile of alignment saturation (fraction of invariant positions), with 95% bootstrap intervals; r is the correlation between ΔΔG and conservation among mutations associated with disease in each tercile. **b**, Area under the curve of ΔΔG and of conservation within strata of site conservation; conservation cannot discriminate within the invariant stratum.

Our results support but also qualify the shared-component interpretation. Across the divergence range represented by the analyzed alignments, conservation never renders ΔΔG redundant, although deeper alignments reduce its added value by more than 40%. The families analyzed here are UniRef50 clusters, in which the members share at least 50% sequence identity with the cluster representative; even the deepest alignments therefore span a limited evolutionary distance. We cannot tell from these alignments whether conservation alone absorbs the stability term over much longer distances, although the trend suggests it might. Analysis of families spanning distant phyla, such as the deep phylogenies used to trace cancer driver mutations (Rochman et al. 2020), might settle the question.

### Stabilizing mutations are rare and consistent with the resolution limit

Amino acid replacements with a predicted stabilizing effect are rare among disease-associated mutations and fall within the resolution limit. Only 2% of the disease-associated mutations were predicted to stabilize the respective proteins by more than 0.5 kcal per mole, and these mutations occurred at more exposed positions than destabilizing mutations (median relative solvent accessibility 16% versus 5%; Mann–Whitney P = 3 × 10⁻⁷; 91 mutations with accessibility values), where small favorable values are expected. Predicted stabilization was twice as frequent among benign mutations (3.9% versus 1.9%; ratio 2.0; 95% bootstrap interval 1.5–2.6; Fisher’s exact test, P = 1 × 10⁻¹³; Table 2).

Overstabilization has been proposed to cause disease in individual cases (Witham et al. 2011; Stefl et al. 2013; Gerasimavicius et al. 2022), but at our scale, the effect lies at or below the resolution of the global folding calculation.

### Mutational vs selection effects

Mutational processes explain benign mutations significantly better than disease-associated mutations. For each ordered amino-acid pair, we calculated the expected single-base non-synonymous flux, namely, the rate at which a single-nucleotide change in a codon for the first residue yields replacement with the second one, weighted by the human codon usage and the relative rates of transitions, transversions, and CpG deamination (Methods). Across all 380 ordered pairs, observed counts of benign mutations closely matched the expectation from the mutational flux, whereas disease-associated mutation counts matched the expected values less closely (Spearman ρ = 0.99 versus 0.91; among the 150 pairs connected by a single-nucleotide change, ρ = 0.88 versus 0.74; difference 0.14; 95% bootstrap interval 0.07–0.21; Fig. 6a); we attribute these deviations to the selection affecting the disease-associated sites to a greater extent than the sites of benign mutations. Compared with the overall proteome composition, among the residues replaced by mutations, cysteine and tryptophan showed the strongest disease-specific enrichment (Fig. 6c), being replaced, respectively, 2.3 and 1.4 times as often as their abundance predicts among disease-associated mutations, but 0.49 and 0.40 times as often among benign mutations. Mutations to cysteine or tryptophan are similarly enriched in both sets (2.6 and 2.4 times as often as their abundance predicts for cysteine, and 2.4 and 2.5 times for tryptophan, among disease-associated and benign mutations, respectively). Arginine, by contrast, is enriched in both sets, more so among benign mutations due to the hypermutability of CpG sites rather than selection.

**Fig. 6:**
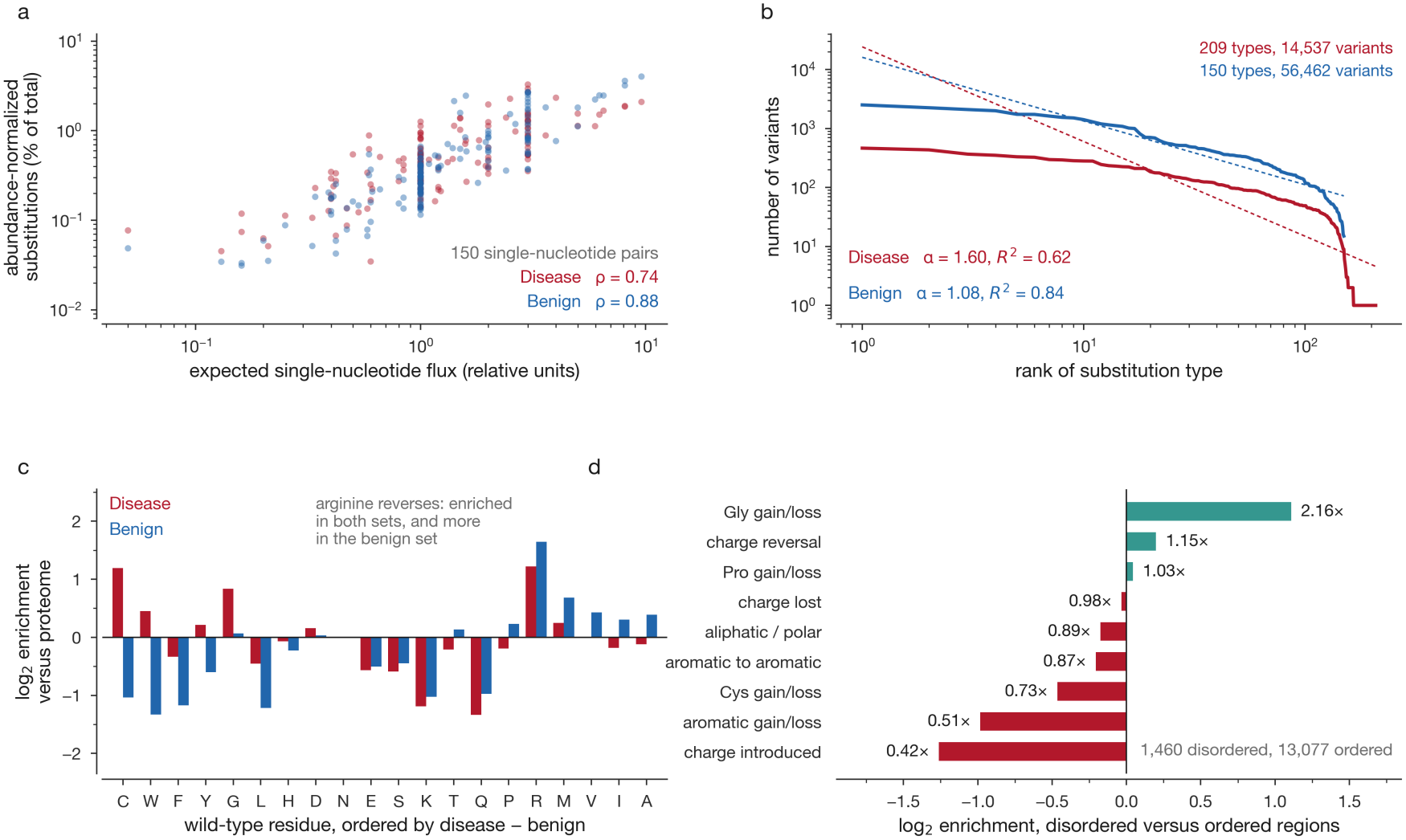
Contributions of mutational flux, selection, and protein disorder to the disease-associated and benign mutations. **a**, Substitution counts divided by the proteome frequency of the wild-type residue, as a percentage of the normalized total of each set, against the expected single-nucleotide flux, for the 150 ordered amino acid pairs connected by a single-nucleotide change; ρ is the Spearman correlation over these pairs. Both axes are logarithmic. We excluded the 86 disease-associated mutations that require more than one nucleotide change. **b**, Rank–frequency structure of both sets with fitted power laws. **c**, Enrichment of each wild-type residue against proteome composition in the two sets, ordered by their difference. **d**, Enrichment of each substitution class among disease-associated mutations in disordered regions (n = 1,460) relative to those in ordered regions (n = 13,077).

Disease-associated mutations in disordered regions, to which no folding free energy values could be assigned, differ in chemical composition from those in ordered regions. Glycine changes are more than twice as common in disordered regions as in ordered ones (29% versus 13%; Fisher’s exact test, P = 6 × 10⁻⁴⁸), whereas charge introduction and aromatic changes are rarer (Fig. 6d). This composition of the mutated residues suggests a major role for flexibility and spacing rather than packing. We could not make this comparison for benign mutations because we did not annotate disorder in that set (Methods).

## Discussion

Amino acid replacements can cause disease through a variety of effects on proteins, particularly direct impairment of function, protein destabilization (or, less likely, over-stabilization), or altered protein–protein or protein–nucleic acid interactions (Stefl et al. 2013; Sahni et al. 2015). The findings reported here show that, although each of these factors is likely to be relevant, protein destabilization is the dominant factor in inherited disease. The destabilizing mutations manifest their impact mostly at specific positions in the polypeptide chain rather than at the chemistry of the amino acids involved. Disease-associated mutations destabilize rather than stabilize proteins at a 30:1 ratio compared to only 8:1 among benign mutations in the same proteins. Moreover, this enrichment increases markedly and steadily with the magnitude of the destabilizing effect. The dominant role of the replacement position aligns with the long-standing observation that a small set of buried positions, including those that form the folding nucleus (Abkevich et al. 1994), is central to protein stability. Missing radical replacements do not explain the position dominance: a lethal radical replacement at a core position never appears in the disease-mutation dataset, yet disease-associated mutations include far more radical replacements than expected, even at buried, invariant positions.

The demonstration that position in the polypeptide chain is the key determinant of both protein stability and genetic disease links protein biophysics with population-level observations. The number of residues compatible with the native local structure varies greatly across positions (Ding and Dokholyan 2006; Dokholyan 2008), reflecting the non-uniform organization of the protein structural space (Dokholyan et al. 2002; Deeds et al. 2003; Dokholyan 2005). A position compatible with only one or a few residues is highly intolerant to mutation, whereas one compatible with many residues is tolerant. Our observations show how this principle applies to human population data and reveal the key role of mutation-intolerant positions in disease.

The relationship between evolutionary conservation and the free energy cost of mutations fits within the same explanatory framework. The weak correlation between the two measures, even though partially explained by the shallowness of the alignments analyzed here, together with the gain in predictive power from combining both measures, suggests that thermodynamics and evolutionary constraint are distinct, but not independent determinants of pathogenicity. Selection for stability alone, without a functional criterion, reproduces most of the conservation pattern in real protein domains (Dokholyan and Shakhnovich 2001). We therefore interpret conservation as a stability baseline plus a functional excess, rather than as an alternative to thermodynamics. The conservation score and the computed free energy change are not equivalent estimates of the same quantity. Indeed, the conservation score integrates substitutions over evolutionary time and includes the functional term, whereas ΔΔG estimates only the stability term for a single substitution. Conversely, ΔΔG distinguishes between variants where conservation saturates. In the limit of deep and accurate alignments, conservation includes the stability term along with the functional term, so it should subsume ΔΔG and remain the better single measure. In practice, depth trades against alignment confidence, because distant homologs align less reliably, and many human proteins lack deep families. Alignment depth therefore determines the practical interplay between the two measurements, whereas the functional term sets the difference in principle.

At least four factors can limit our conclusions. First, all ΔΔG values are estimates, not measurements, whereas conservation is measured directly but is limited by alignment accuracy and depth. The resolution limit of ΔΔG matters because more than one third of disease-associated mutations fall within it. We draw no conclusions from the unresolved band and instead rely on the asymmetry and severity gradient, which involve only ΔΔG values with magnitudes above the resolution limit. Second, curation biases disease-associated mutations toward particular genes, and we assume, but cannot demonstrate directly, that the gnomAD variants are benign. Third, our alignments come from UniRef50 clusters and cover a limited evolutionary distance, so the depth dependence we report might not extend to alignments spanning distant phyla. Two types of experiments address these limitations: stability measurements at the current scale (Tsuboyama et al. 2023) and deep mutational scans that yield complete substitution matrices at individual positions (Fowler and Fields 2014; Livesey and Marsh 2023). These experiments could help compare site- and substitution-level effects with measured energetics and test whether ΔΔG retains its advantage over conservation beyond the resolution limit. We expect this advantage to shrink at deeply aligned positions and persist at saturated positions. Fourth, no current method reliably estimates changes below approximately half a kilocalorie per mole (Pucci et al. 2018; Sanavia et al. 2020; Pancotti et al. 2022). This limit matters less than it might appear because changes of this magnitude are also below the free energy of thermal fluctuations at body temperature (RT ≈ 0.6 kcal mol⁻¹). Mutations in that range are probably close to neutral for stability, but we cannot assign them a sign, and we do not interpret individual values as evidence of neutrality.

## Materials and Methods

### Disease-variant cohort

We obtain disease-associated missense mutations from reviewed human UniProtKB entries (UniProt Consortium 2025). For each gene, we confirm that the accession matches the gene symbol before accepting a variant. We extract variants from Natural variant features, retaining only those with single-residue original and alternative sequences. We identify diseases from structured DISEASE comments and link each disease to a variant using the acronym in the variant description. We do not parse free-text descriptions because they yield internal abbreviations rather than disease names, which can map incorrectly to disease ontologies. We resolve disease terms against Mondo (Vasilevsky et al. 2026) using the EMBL-EBI OLS4 service. If a name returns no term, we store it as unmapped rather than assigning it to the ontology root.

### Population control cohort

We retrieve benign mutations for the same proteins from the gnomAD v4 interface (Karczewski et al. 2020; Chen et al. 2024), querying the Ensembl transcript designated as canonical by UniProt. The transcript defines residue numbering: a gene-level query returns variants numbered by whichever transcript the aggregating pipeline chooses, and those numbers can point to residues other than those in our reference sequence. We parse protein consequences from HGVSp, retain only variants whose reported wild-type residue matches the canonical sequence at that position, and discard those that do not. We exclude variants already included among the disease-associated mutations, apply a minimum allele frequency of 10⁻⁵, and select the most common alleles first until the remaining set matches the number of disease-associated mutations in each protein. A stricter frequency threshold increases the contrast between the two sets: at 10⁻², with 157 benign mutations on supported coordinates, the AUC for ΔΔG rises from 0.69 to 0.78 because the most common alleles are the least destabilizing (mean +0.11 kcal mol⁻¹). Allele frequency and ΔΔG are only weakly correlated across benign mutations (*r* = −0.06 on the logarithm of frequency), so we use the conservative threshold by default. We process benign mutations through the same structure, energy, accessibility, and conservation pipelines as the disease-associated mutations, without changing any parameters.

### Structure resolution

We require each structure to contain the mutated residue. We identify candidates from UniProt-PDB cross-references and rank them first by whether they cover the site, then by method, resolution, and coverage. We make three corrections and verify each against the coordinates. First, many recent cryo-EM depositions are available only in mmCIF format, so we convert the atom_site table. Second, UniProt reports chain ranges using UniProt numbering, whereas PDB files use author numbering; we therefore map positions using the PDBe SIFTS residue-level correspondence (Dana et al. 2019). Third, because SIFTS maps the entity sequence, including residues absent from the density, we inspect each candidate’s atomic coordinates to confirm that the chain contains the expected wild-type amino acid.

When no experimental entry contains the residue, we use the AlphaFold model (Jumper et al. 2021; Varadi et al. 2024). If neither is available, we report no value and record the reason; we never use a default or substitute structure. The AlphaFold database provides full-length models only for proteins of up to 2,700 residues (AlphaFold Protein Structure Database 2026); 349 of the 352 disease-associated mutations without a structure fall in 11 longer proteins. For every prediction, we store the entry, chain, author residue number, method, resolution, model version, and a SHA-256 digest of the coordinate file, allowing us to re-derive any value after the source databases change. We grade each prediction based on its coordinates and report, but exclude from all summary statistics the predictions on experimental structures with resolution worse than 3.5 Å and models with confidence below 70.

We repeat the comparison separately for energies computed on experimental structures and predicted models. Both subsets show the same asymmetry among disease-associated mutations—26:1 for experimental structures and 32:1 for predicted models— and both distinguish disease-associated mutations from benign ones (AUCs of 0.64 and 0.70, respectively). Thus, predicted coordinates do not account for the difference between the two sets.

### Intrinsic disorder

We identify disorder using per-residue confidence in the AlphaFold model and UniProt Region features whose descriptions indicate disorder. If the model has high confidence for a residue, structural evidence overrides a sequence-based disorder call, and we record the disagreement. Checking the description is essential: UniProt uses the Region feature type for interaction interfaces and catalytic domains as well as disordered segments, so relying on the feature type alone would incorrectly classify folded domains as unstructured. We apply this disorder classification to disease-associated mutations. For benign mutations, the low-confidence exclusion instead removes variants at poorly ordered residues.

### Folding free-energy change

We predict changes in folding free energy using Eris2 (v4.2), the latest version of the Eris stability estimator (Yin et al. 2007a, 2007b; Ekambaram et al. 2026). Eris2 combines five cross-validation models, each using an ESM-2 embedding (Lin et al. 2023) for a 31-residue window centered on the mutation, along with geometric features of the local environment, including nearby Cα and heavy atoms and DSSP hydrogen-bonding assignments (Kabsch and Sander 1983). We use the mean of the five model outputs as the prediction and run all predictions in a fixed container image. Positive values indicate destabilization. Eris2’s published benchmark error of 0.47 kcal mol⁻¹ defines the interval within which individual values cannot be resolved. We report values with a magnitude below 0.5 kcal mol⁻¹ as unresolved: we assign them no sign and do not treat an individual value as evidence of neutrality.

### Solvent accessibility

We calculate the solvent-accessible surface area from the coordinates used for the energy calculation, using the Shrake–Rupley method (Shrake and Rupley 1973), and express it relative to the per-residue maxima reported by Tien et al. (2013). Following Rost and Sander (1994), we classify residues as buried below 9% relative accessibility, partially buried from 9% to 36%, and exposed at 36% or above. Because accessibility depends only on atomic positions, we compare the two measurements directly.

We use an accessibility value only if the residue in the profile matches the mutation’s wild-type residue. Each profile follows the numbering in its coordinate file; for profiles sourced from PDB, this is author numbering. As a result, looking up a value by position alone returns a different residue when the numbering differs. Among the 7,066 disease-associated mutations resolved by position, 1,850 match a different residue, all in PDB-sourced profiles. These mismatched values do not correlate with true accessibility; excluding them raises the correlation between burial and energy from 0.23 to 0.34. We report all accessibility statistics using the checked values.

We compare the burial of mutated sites with a random sample of the human proteome. Because calculating burial requires coordinates for every residue in a protein, we build the background from AlphaFold models rather than deposited structures, which cover proteins unevenly and often include only isolated domains. We draw 305 proteins using a fixed random seed to ensure reproducibility, then process each model through the same accessibility pipeline used for the two sets (110,889 residues in total). This sample size captures the proteome’s burial distribution; profiling more models does not meaningfully change it. We use the background only as a reference distribution.

### Evolutionary conservation

We define each homologous family as the members of the protein’s UniRef50 cluster (Suzek et al. 2015). Searching by gene symbol across taxa does not assess homology and can return unrelated proteins. We exclude members whose lengths differ substantially from the reference and sample large families evenly across the identity range, ensuring each family captures the cluster’s full divergence rather than just its closest members. We align each homolog to the human reference using banded Needleman–Wunsch alignment with affine gaps (Needleman and Wunsch 1970), then weight sequences using the Henikoff position-based scheme (Henikoff and Henikoff 1994).

We define conservation as 1 − *H* / log₂(min(20, *N*)), where *H* is the Shannon entropy of the column (Shannon 1948), *calculated as H* = −Σ*ₐ pₐ* log₂ *pₐ*. The sum is over the amino acid types observed in the column, and *pₐ* is the Henikoff-weighted frequency of type a, computed as the sum of sequence weights carrying a divided by the sum of weights for all sequences aligned at that column. *N* is the number of aligned sequences. We normalize by the realized alphabet rather than by log₂20 because a column observed in six sequences cannot exceed log₂6 bits; using a fixed denominator would impose a floor determined by sample size rather than selection. Columns with fewer than 20 aligned sequences have no reported value, rather than a value of zero. We use a conservation value for a mutation only when the alignment’s reference residue matches the mutation’s wild-type residue.

### Analysis

We report differences between groups as effect sizes with 95% intervals and add significance levels for the principal comparisons. At our sample sizes, even small effects reach significance, so we base our conclusions on effect sizes. As a measure of discrimination, we use the Mann–Whitney statistic, expressed as area under the curve. Ties are frequent because conservation saturates and many mutations receive the same score. We collapse observations with identical scores into a single point on the curve, so tied observations contribute one straight segment between neighboring points; ordering tied observations arbitrarily would trace a staircase and inflate the area. At a given severity threshold, we express the enrichment of disease-associated mutations over benign mutations as a ratio of proportions, *p₁/p₂*, where *pᵢ* is the fraction of set *i* that exceeds the threshold. We calculate its confidence interval using the Katz method (Katz et al. 1978). Specifically, we take the standard error of log(*p₁/p₂*) as √[(1 − *p₁*)/(*n₁p₁*) + (1 − *p₂*)/(*n₂p₂*)], construct a symmetric interval on the log scale, and exponentiate it. The log scale keeps the interval positive and accommodates the skew of a ratio estimator. We use Pearson correlation coefficients unless stated otherwise. To determine whether the energetic effect is attributable to the site or the substitution, we analyze residues carrying three or more distinct disease alleles, using position as the grouping factor in a one-way decomposition. Let *k* be the number of positions, *nᵢ* the number of distinct alleles at position *i*, and *N* = Σ*ᵢ nᵢ* the total number of variants included in the decomposition. We partition the total sum of squares of the computed energies into between-position (SS_b_) and within-position (SSw) terms, with mean squares MS_b_ = SS_b_ /(*k* − 1) and MS_w_ = SS_w_ /(*N − k*), and report two quantities. The intraclass correlation, ICC = (MS_b_ − MS_w_) /(MS_b_ + (*n₀* − 1) MS_w_), estimates the fraction of variance attributable to position, where *n₀*= (*N* − Σ*ᵢ nᵢ² / N*) / (*k* − 1) is the standard correction for unequal group sizes. ICC approaches 1 when every allele at a position yields the same energy and 0 when position carries no information. The effect size η² = SS_b_ /(SS_b_ + SS_w_) is the fraction of the sample’s total variance accounted for by position. We fit combined discriminators as logistic models using features standardized across both sets. We fit and evaluate these models on the same mutations; fivefold cross-validation changes the reported areas by less than 0.001. The number of mutations varies by analysis requirements, so we report *n* with every figure. We limit comparisons to proteins present in both sets, and we do not substitute a default value for missing data.

We obtain bootstrap intervals by resampling proteins with replacement (2,000 resamples; 10,000 for the two-sided bootstrap P values, taken as twice the smaller fraction of resampled differences on either side of zero; 1,000 for the burial slope ratio; 500 for logistic models), which accounts for the dependence among mutations in the same protein; the tercile gains are the exception (see Alignment depth). For variance decomposition and position-level correlations, we resample positions; for mutational flux, we resample amino acid pairs (5,000 resamples). We compare distributions using the two-sided Mann–Whitney test, proportions using Fisher’s exact test or the χ² test, and per-protein means using the sign test. We test the between-position variance using the F test of the one-way decomposition, and we obtain the interval for the within-position correlation by the Fisher z transformation. We compare the burial classes of each set with the proteome proportions using the χ² goodness-of-fit test and report its effect size as Cramér’s V = √(χ²/2n). We test the observed number of radical replacements against the mutational expectation using a normal approximation to the Poisson-binomial distribution, in which each mutation is radical with the probability expected for its wild-type residue.

These tests treat mutations as independent, so we regard the protein-level bootstrap intervals as the more conservative measure of uncertainty.

We define the expected single-base non-synonymous flux between an ordered pair of amino acids, *a → b,* as μ(a→b) = Σ*_c_ f(c)* Σ*_c_*_′_ *r(c→c′) I*[*aa(c′) = b*]. Here, *c* ranges over the codons encoding *a*, and *c′* over the codons reachable from *c* through a single-nucleotide substitution. The term *f(c)* is the frequency with which the human genome uses codon *c* (Nakamura et al. 2000), normalized across the codons for *a; aa(c′)* is the amino acid encoded by c′; and *I*[·] equals 1 if that amino acid is b and 0 otherwise. The weight *r(c→c′)* is the relative rate of the underlying nucleotide substitution: 1 for a transversion, 3 for a transition, and 10 for a C→T change within a CpG dinucleotide, since a methylated cytosine in this context deaminates an order of magnitude faster than background. This flux is a mutational expectation determined by the genetic code and the chemistry of DNA damage. It contains no information about selection; we therefore interpret departures of the observed counts from it as evidence of selection. When we compare observed counts with the flux, we use all 56,462 benign variants and divide the count of each pair by the proteome frequency of its wild-type residue. The 230 pairs that no single-nucleotide change connects have zero flux and inflate the correlation over all 380 pairs (difference between the two sets 0.08; 95% bootstrap interval 0.06–0.11), so we also report the 150 connected pairs. Without the normalization, the difference over these 150 pairs is 0.06 (−0.03 to 0.16).

### Substitution chemistry

We score each substitution, *a → b,* using the BLOSUM62 matrix (Henikoff and Henikoff 1992), and classify it as radical if its score is negative. For a mutation with wild type *a*, the expected fraction of radical replacements in the mutational dataset is Σ*_b_* μ(a→b) *I*[B(a,b) < 0] / Σ*_b_* μ(a→b), where μ is the single-base flux defined above. For a set, we take the mean of this expectation across its mutations, adjusting for each set’s wild-type composition, and report the observed fraction divided by the expectation. To separate chemistry from position, we center the computed energy and BLOSUM62 score at the position means for residues carrying three or more distinct disease alleles, then correlate the residuals. The share of total variance attributable to chemistry within positions is the squared residual correlation multiplied by the within-position share of the total sum of squares.

### Alignment depth

To assess how alignment depth affects ΔΔG, we rank proteins found in both sets by the fraction of aligned positions with a conservation value of 1, then divide them into terciles (up to 22%, 23–36%, and 37% or more invariant positions). Within each tercile, we compare conservation alone with a logistic model combining conservation and computed energy. We score the model using fivefold cross-validation and estimate 95% intervals for the gain from 200 bootstrap resamples. We also measure the discrimination of each measure across site-conservation strata: equal to 1, 0.9 to 1, 0.7 to 0.9, and below 0.7.

Because we cap families at 200 sampled members, family size varies little across proteins, so we do not use it as a measure of depth.

## Data availability

An interactive supplement recomputes every figure and statistic in the manuscript from the underlying records and provides access to the records and the interfaces that generate them [10.5281/zenodo.25762940]. We compute the values reported here from the database state of October 12, 2026. All source data come from public databases: UniProtKB (UniProt Consortium 2025), PDBe/SIFTS (Dana et al. 2019), the AlphaFold Protein Structure Database (Jumper et al. 2021; Varadi et al. 2024), gnomAD (Karczewski et al. 2020; Chen et al. 2024), UniRef50 (Suzek et al. 2015), and Mondo (Vasilevsky et al.

2026).

## Acknowledgments

This work was supported by the NIH grants R35 GM134864 and 1R01 AT012053 to N.V.D.

